# Dynamic Notch signaling regulates the temporal control of endocycling in the *Drosophila* proventriculus

**DOI:** 10.64898/2026.12.10.772957

**Authors:** Ben Ewen-Campen, Sylvia Langer, Norbert Perrimon

## Abstract

The *Drosophila* proventriculus, located at the junction of the foregut and midgut, contains a specialized population of chitin-producing cells that continually endocycle throughout the fly’s life. The entry into the endocycle in these cells appears to be regulated in a steady, clock-like fashion, with ∼3-4 cells entering the endocycle each day, yet the signaling mechanisms that regulate this process are unknown. Here, we show that dynamic Notch signaling regulates the endocycle in this tissue, with Notch activity repressing the endocycle, and that episodic Notch downregulation in individual cells produces a cell-autonomous pro-endocycle signal.

## Description

The *Drosophila* proventriculus is a specialized organ at the foregut-midgut juncture that produces the peritrophic membrane (PM), among other functions (Ewen-Campen et al., 2026; King, 1988; Zhu et al., 2024). We previously identified a population of chitin-producing cells in a region (“Zone 4”) that continuously increase in ploidy via endocycling throughout the fly’s life, allowing the fly to maintain sufficient PM production levels as neighboring cells are lost during aging (Ewen-Campen et al., 2026). In older flies, this endocycling is caused by loss of nearby cells due to aging, whereas in younger flies there is continual endocycling at the posterior-most edge of Zone 4 that occurs in the absence of detectable damage and is therefore presumably regulated by homeostatic cell signaling.

The signaling pathways regulating endocycling in this tissue are unknown, but Notch signaling is an intriguing candidate (Bray, 2016; Hori et al., 2013). Notch has a known function in regulating mitosis-to-endocycle control in the somatic ovary (Deng 2001,López-Schier 2001), and we have previously shown that *Notch-RNAi* in Zone 4 causes an increase in endocycling, suggesting that Notch signaling restricts entry into the endocycling (Ewen-Campen et al., 2026). Our previous scRNAseq atlas suggests that the Notch ligand, as well as receptors Delta and Serrate are expressed in or near the border between Zone 4 and Zone 3, including in a transcriptionally-distinct cell cluster corresponding to 1-2 cell diameter band between the two zones (Ewen-Campen et al., 2026).

Staining with *Notch-Gal4* and an anti-Notch antibody demonstrated that Notch is expressed primarily in Zone 3 with enrichment precisely at the border between Zone 3 and Zone 4 (Figure A). Co-staining with the Zone 4 marker *Chs2-Gal4* revealed that Notch expression is enriched specifically in a ring of small, diploid cells at the posterior-most edge of Zone 4 (Figure B). To test whether Notch expression is static or dynamic (on-off), we crossed *Notch-Gal4* to *UAS:TransTimer*, which combines a fast-folding, fast-decaying edGFP with a slow-decaying RFP to reveal transcriptional dynamics (He et al., 2019). We found that *Notch-Gal4* expression is dynamic (arrows in Figure C) indicating that Notch ligand expression alternates between high and low in individual cells. Similarly, *Su(H)Gbe::TransTimer*, a reporter of downstream Notch pathway activity, was dynamic, illustrating that pathway activity modulates in individual cells.

Together, these results suggest a model in which Notch-ON activity restricts endocycling, while transient periods of Notch-OFF allow cells to enter into the endocycle. To test this directly, we used a split-intein Gal4 line (*71F06::Gal4N-Int ∩ DeltaGal4-C-int, tubGal80ts*) to drive loss-of-function and gain-of-function Notch reagents (*Notch-RNAi* and *UAS:Notch-ICD*) specifically in the cells at the boundary of Zone 4 and Zone 3, including only the anterior-most Zone 3 cells and posterior-most Zone 4 cells (Ewen-Campen et al., 2026). In these experiments, *Notch-RNAi* caused a significant increase in EdU+ incorporation, a marker of endocycling, whereas *Notch-ICD* caused the converse (Figure E,F). Thus, active Notch signaling represses endocycling whereas Notch loss-of-function enhances endocycling. Driving *Notch-RNAi* or *UAS:Notch-ICD* in “Zone 3-4 border cells” immediately posterior to Zone 4 using *Lgr1-Gal4* (Ewen-Campen et al., 2026) did not affect endocycling (data not shown), further demonstrating that Notch activity is required in the posterior-most Zone 4 cells, not in the anterior-most Zone 3-4 border cells, to influence endocycling.

To test if this effect is cell autonomous, we generated FLP-out clones expressing a *mCherry-RNAi* (negative control), *Notch RNAi*, or RNAi against the Notch receptor *Delta*. Two days after clone induction, we measured EdU incorporation in GFP+ cells, and found that *Notch-RNAi* clones were significantly more likely to be EdU+, indicating that Notch activity acts cell autonomously to restrict endocycling (Figure G,H). In contrast, *Delta-RNAi* clones were not enriched for EdU+, indicating it is Notch-expressing cells, not Delta-expressing cells, which restrict endocycling (Figure G,H).

Previously, we have shown that there is a steady linear increase in cells endocycling in this tissue, with roughly 3-4 cells per day entering the endocycle (Ewen-Campen et al., 2026). Here, our results indicate that dynamic Notch signaling contributes to this clock-like activation of the cell cycle (Figure I). Notch is broadly expressed throughout the border between Zone 3 and 4 and restricts endocycling, and transient Notch downregulation leads to cell cycle progression (FIgure I). The upstream signals that modulate Notch signaling remain to be identified. Interestingly, dynamic Notch activity has been observed in multiple *Drosophila* tissues during development (He et al., 2019), and has been demonstrated as an important signaling mode in the context of the developing *Drosophila* eye (Couturier et al., 2026), suggesting that temporal Notch dynamics may function both during development and in adult homeostasis.

**Figure.**
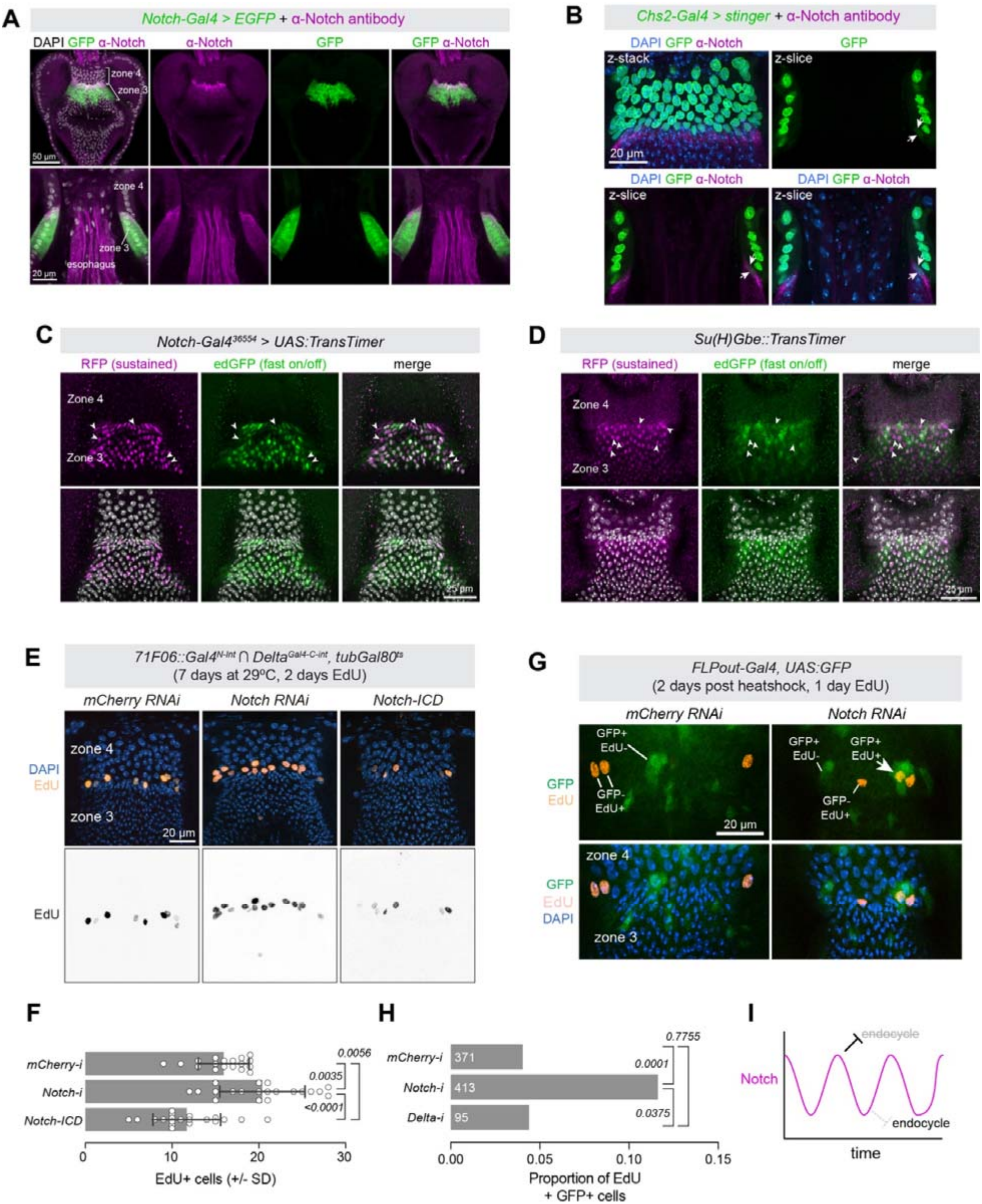
Dynamic Notch signaling regulates the endocycle in the *Drosophila* proventriculus. (A) *Notch-Gal4* and anti-Notch antibody staining illustrate Notch expression at the boundary between Zone 3 and 4. Top row is a maximum intensity projection, bottom row is a higher magnification z-slice. (B) Notch is expressed in the posterior-most rows of Zone 4 cells, indicated with *Chs2-Gal4*. Arrows indicate GFP+Notch+ cells. (C) *Notch-Gal4* expression is dynamic. Arrows indicate cells which recently switched from Notch-on to Notch off, indicated via TransTimer-RFP (slow on/off) and negative for TransTimer-edGFP (fast on/off). (D) Notch target *Su(H)Gbe-Gal4* is also dynamic. (E) *Notch-RNAi* specifically in cells at the border of Zone 3-4 increases endocycling, and *UAS:Notch-ICD* decreases endocycling. (F) Quantification of data in (E). Statistical test is an ordinary one-way ANOVA. (G) Notch acts cell-autonomously to restrict endocycling. Clonal analysis of *mCherry-RNAi* (control) versus *Notch-RNAi* clones. (G) Quantification of EdU+ staining in GFP+ clones in the indicated genotypes. Statistical tests are Fisher’s exact test. Sample sizes refer to number of GFP+ clones scored, from 95 (*mCherry-RNAi*), 105 (*Notch RNAi*), and 29 (*Delta-RNAi*) adult flies. (I) Cartoon model of dynamic Notch regulation of endocycling: high levels of Notch repress endocycling, while transient downregulation of Notch permits endocycling. Anterior is up in all panels.

## Methods

Fly husbandry, antibody staining, imaging, and EdU+ staining were all performed as described in (Ewen-Campen et al., 2026). The anti-Notch antibody used was C17.9C6 (Developmental Studies Hybridoma Bank, used at 1:100). For FLP-out clones, adult fly vials were heatshocked for 20-25 minutes at 37ºC, transferred to EdU+ food after 24 hours, and dissected and stained after an additional 24 hours.

Reagent Table.

| **Reagent** | **Source details** |
|---|---|
| *Notch-Gal4* | Bloomington Stock Center: BL36554 |
| *Chs2-Gal4* | BL93534 |
| *Su(H)Gbe::edGFP / Su(H)Gbe::RFP* | Perrimon lab |
| *UAS:TransTimer* | BL93411 |
| *71F06::Gal4N-Int ∩ DeltaGal4-C-int, tubGal80ts* | Perrimon lab, Ewen-Campen *et al* 2026 |
| *hsFLP* | BL1929 |
| *FLP-out-Gal4, UAS:GFP* | BL4411 |
| *mCherry RNAi* | BL35785 |
| *Notch RNAi* | BL33611 |
| *Delta RNAi* | BL28032 |
| *UAS-Stinger* | BL90920 |
| *UAS:2xEGFP* | BL60292 |
| anti-Notch antibody | Development Studies Hybridoma Bank C17.9C6, used at 1:100 |

## Literature Cited

Bray, S. J. (2016). Notch signalling in context. Nat. Rev. Mol. Cell Biol. 17, 722–735.

Couturier, L., Luna-Escalante, J., Mazouni, K., Mestdagh, C., Phan, M.-S., Tinevez, J.-Y., Schweisguth, F. and Corson, F. (2026). Pulsatile dynamics propagate crystalline order in the developing Drosophila eye. Dev. Cell 61, 372–384.e7.

Ewen-Campen, B., Chen, W., Tattikota, S. G., Liu, Y., Hu, Y. and Perrimon, N. (2026). The Drosophila proventriculus lacks stem cells but compensates for age-related cell loss via endoreplication-mediated cell growth. Nat. Commun. 17, 2086.

He, L., Binari, R., Huang, J., Falo-Sanjuan, J. and Perrimon, N. (2019). In vivo study of gene expression with an enhanced dual-color fluorescent transcriptional timer. eLife 8, e46181.

Hori, K., Sen, A. and Artavanis-Tsakonas, S. (2013). Notch signaling at a glance. J. Cell Sci. 126, 2135–2140.

King, D. G. (1988). Cellular organization and peritrophic membrane formation in the cardia (Proventriculus) of Drosophila melanogaster. J. Morphol. 196, 253–282.

Zhu, H., Ludington, W. B. and Spradling, A. C. (2024). Cellular and molecular organization of the Drosophila foregut. Proc. Natl. Acad. Sci. 121, e2318760121.

